# Protocol for CRISPR-Cas9-mediated gene editing of primary human tonsil organoids with CXCL13 detection by flow cytometry

**DOI:** 10.64898/2026.12.08.772313

**Authors:** Casey Beppler, Tatjana Bilich, Adrienne H. Long, Elsa Sola, Nathan A. Bracey, Mark M. Davis

## Abstract

Genetic manipulation of primary human T follicular helper (Tfh) cells is challenging, particularly in experimental models that preserve lymphoid tissue-derived T and B cell phenotypes. Here, we present a protocol to study genetic regulators of human Tfh cell differentiation and function by gene editing in primary human tonsil cells cultured as immune organoids. We describe steps for Cas9-ribonucleoprotein electroporation, organoid assembly, and live-attenuated influenza vaccine stimulation. We then detail procedures for intracellular cytokine staining to identify CXCL13 Tfh cells. For related protocols and further details, please refer to Bracey et al. (2026).^1^

**Graphical abstract:** (1) CRISPR electroporation, (2) organoid + LAIV, and (3) intracellular CXCL13 staining and readout by flow cytometry / ELISA.]

## Before you begin

This protocol describes the specific steps for CRISPR-Cas9-based gene editing of primary human tonsil cells. The same workflow can be adapted for other primary human lymphoid tissues such as lymph nodes and spleen.

## Innovation

This protocol combines CRISPR-Cas9-mediated gene editing with three-dimensional culture of primary human tonsil cells to investigate genetic regulation of Tfh cells. The approach includes three key innovations: 1) electroporation of Cas9-ribonucleoprotein (RNP) complexes into freshly isolated tonsil cells without prior expansion; 2) assembly of gene-edited cells into hydrogel-supported immune organoids; and 3) flow cytometry detection of intracellular CXCL13 to evaluate the effects of genetic manipulation on Tfh cell maturation.

## Institutional permissions

All tonsil tissue used in this protocol was collected under protocols approved by the Stanford University Institutional Review Board (IRB60741 and IRB30837) and the University of Calgary Research Ethics Board (REB24-1330). Written informed consent was obtained from all adult participants or from legal guardians for pediatric patients. Researchers wishing to implement this protocol must obtain equivalent ethics approval from their own institutional review board and must ensure that written informed consent is obtained before tissue collection.

## Preparation: Tonsil Processing

**Timing: [∼3-4h day of surgery]**

Prepare single-cell suspensions from freshly excised tonsil tissue according to Wagar et al.^2^ Cells can be used fresh or cryopreserved for use in downstream steps.

1. Collect freshly excised tonsils immediately after surgery in 50 mL conical tubes containing sterile ice-cold 0.9% saline solution. Keep on ice during transport.
2. In a biosafety cabinet, transfer tonsils to a 100 mm petri dish.
3. Rinse tonsils twice with ice-cold PBS to remove blood and debris.
4. Transfer rinsed tonsils to 50 mL of cold decontamination medium (Ham’s F-12 containing 100 μg/mL Normocin and 200 U/mL Penicillin-Streptomycin) and incubate for ≥ 30 min at 4°C on a rocking platform. **NOTE**: Decontamination medium reduces microbial contamination from the oral cavity and is essential for organoid culture success.
5. Rinse tonsils twice with ice-cold PBS to remove decontamination medium.
6. Transfer tonsils to a fresh 100 mm petri dish. Using sterile scissors and forceps, mechanically dissect the tissue by mincing thoroughly into pieces < 1 mm.
7. Prepare a new 50mL tube with a 100μm cell strainer. Add 10 mL complete medium to wet the cell strainer.
8. Pass the minced tonsil tissue through the 100-μm cell strainer into the 50 mL tube by pressing with the plunger of a 10 mL syringe. Rinse with additional complete medium to help move the cells through the strainer.
9. If required, divide the total strained volume into different tubes with max 30mL per tube.
10. Layer over 15 mL Ficoll Paque in a fresh 50 mL tube. Centrifuge at 400 × g for 30 min at 20-25°C with the brake OFF. **CRITICAL**: Turn the centrifuge brake off for the Ficoll separation step. A brake will disrupt the density gradient and reduce yield.
11. Carefully aspirate and discard the upper layer down to the buffy coat. Transfer the buffy coat interface (mononuclear cells) to a new 50 mL tube using a sterile Pasteur pipette. **NOTE:** The Ficoll-based separation of mononuclear tonsil cells matches that of PBMC preparations.
12. Wash cells twice with complete medium at 400 × g for 10 min at 4°C. Count viable cells.
13. For cryopreservation: resuspend cells at 10^8^ cells/mL in FBS containing 10% DMSO (Thermo Scientific). Distribute into cryovials, place in an isopropanol freezing container, and transfer to -80°C for 16-18 h Move to liquid nitrogen for long-term storage. **PAUSE POINT:** Cryopreserved cells can be stored in liquid nitrogen indefinitely. When thawing, use a 37°C water bath and transfer immediately to 10 mL warm complete medium. Pellet at 400 × g for 5 min before use.

## Preparation of guide RNA (gRNA) and RNP complex formation

Reconstitute gRNA and assemble Cas9-gRNA RNP complexes. Reconstituted gRNA can be stored 1-3 years at -20°C in single-use aliquots (avoid repeated freeze-thaw cycles). RNPs should be kept on ice for immediate use or at -20°C in single-use aliquots for a maximum of 1 month. All gRNA sequences used in the associated study are listed in Table S2 of Bracey et al. (2026). For the purpose of demonstrating the effect of knockout on CXCL13 expression, we have selected BCL6-targeting gRNA as an example. This gene is a master transcription factor for Tfh cells.

**Timing: [1-2h] - All steps are performed under sterile conditions, unless explicitly stated otherwise.**

**NOTE:** Work fast and keep the Cas9 and gRNA solutions on ice unless stated otherwise. Avoid bubbles.

14. Reconstitute synthetic gRNA.
  a. Reconstitute the synthetic gRNAs at 100 µM [= 100 pmol/µL] in TE buffer.
  b. Pulse vortex 30 sec, incubate 5 min at 20-25°C.
  c. Store in single-use aliquots for up to 3 years at -20°C.
  **NOTE:** Use a non-targeting control (NTC) gRNA as a negative control in every experiment.
15. Assemble RNP complexes.
  a. For electroporation in 16-well strips, use 144 pmol gRNA per well. Pipette each gRNA into a separate tube, then add 48 pmol Cas9 protein. Maximum volume 4 µL/reaction.
  b. For electroporation in a cuvette, use 720 pmol gRNA per cuvette. Pipette each gRNA into a separate tube, then add 240 pmol Cas9 protein. Maximum volume 20 µL/reaction.
  c. Mix Cas9 into gRNA thoroughly, gently swirling the pipet tip while pipetting to ensure complete mixing of glycerol and aqueous phases. Avoid bubbles.
  **CRITICAL:** Do not vortex RNP complexes. Vortexing disrupts the gRNA:Cas9 interaction and reduces editing efficiency.
  d. Incubate for 15 min at RT, then keep on ice until electroporation.

## Key resources table

|  |  |  |
|---|---|---|
| LIVE/DEAD Fixable Blue Dead Cell Stain Kit | Thermo Fisher | Cat# L23105 |
| Ficoll Paque Plus | Cytiva | Cat# GE17-1440-02 |
| Dimethyl sulfoxide (DMSO) | Thermo Scientific | Cat# J66650.AK |
| Recombinant Human BAFF (carrier-free) | BioLegend | Cat# 559606 |
| VitroGel ORGANOID-1 hydrogel matrix | The Well Bioscience | Cat# VHM04-1 |
| Cell Recovery Solution | The Well Bioscience | Cat# MS04-100 |
| DNase I, grade II, from bovine pancreas | Roche | Cat# 10104159001 |
| Platinum II Hot-Start PCR Master Mix | Invitrogen | Cat# 14000014 |
| ***Critical commercial assays*** |  |  |
| BLC/CXCL13 Human ELISA Kit | Invitrogen | Cat# EHCXCL13 |
| Cytofix/Cytoperm Fixation Permeabilization Solution Kit | BD Biosciences | Cat# 554714 |
| ***Deposited data*** |  |  |
| Raw and processed single-cell RNA-seq data (associated study) | Bracey et al. (2026) | GEO: GSE270554 |
| ***Software and algorithms*** |  |  |
| FlowJo v.10.10.0 | TreeStar | https://www.flowjo.com |
| GraphPad Prism v.10.2.3 | GraphPad | https://www.graphpad.com/ |
| Synthego ICE Analysis 2019, v3.0 | Synthego | https://ice.synthego.com |
| ***Other*** |  |  |
| NovoCyte Penteon Flow Cytometer (5-laser) | Agilent | n/a |
| 96-well V-bottom plates | Corning or other | n/a |
| 96-well U-bottom plates | Corning or other | n/a |
| 100-µm cell strainers | BD Falcon or other | n/a |
| FLUMIST QUADRIVALENT (live attenuated influenza vaccine, LAIV) | MedImmune, LLC | Cat# NDC 66019-310-01 |
| RPMI 1640 with Glutamax | Thermo Fisher | Cat# 61870127 |
| Fetal Bovine Serum | GeminiBio | Cat# 100-700-500 |
| Penicillin-Streptomycin | Thermo Fisher | Cat# 15140122 |
| MEM Non-Essential Amino Acids | Thermo Fisher | Cat# 11140050 |
| Sodium Pyruvate | Thermo Fisher | Cat# 11360070 |
| Insulin-Transferrin-Selenium | Thermo Fisher | Cat# 41400045 |
| Normocin | InvivoGen | Cat# ant-nr-2 |
| Dulbecco’s Modified PBS | Thermo Fisher | Cat# 10010049 |
| EDTA | Invitrogen | Cat# 15575020 |

## Materials and equipment

### Complete medium

| **Reagent** | **Final concentration** | **Amount** |
|---|---|---|
| RPMI 1640 with Glutamax | NA | 430 mL |
| Fetal Bovine Serum | 10% | 50 mL |
| Penicillin-Streptomycin (100x) | 1x | 5 mL |
| MEM Non-Essential Amino Acids (100x) | 1x | 5 mL |
| Sodium Pyruvate (100 mM) | 1 mM | 5 mL |
| Normocin (50 mg/mL) | 100 µg/mL | 1 mL |
| Insulin-Transferrin-Selenium Supplement (100x) | 1x | 5 mL |
| Total | NA | 500 mL |

[Store at 4˚C for up to 4 weeks. Warm to 37˚C before use]

### FACS buffer

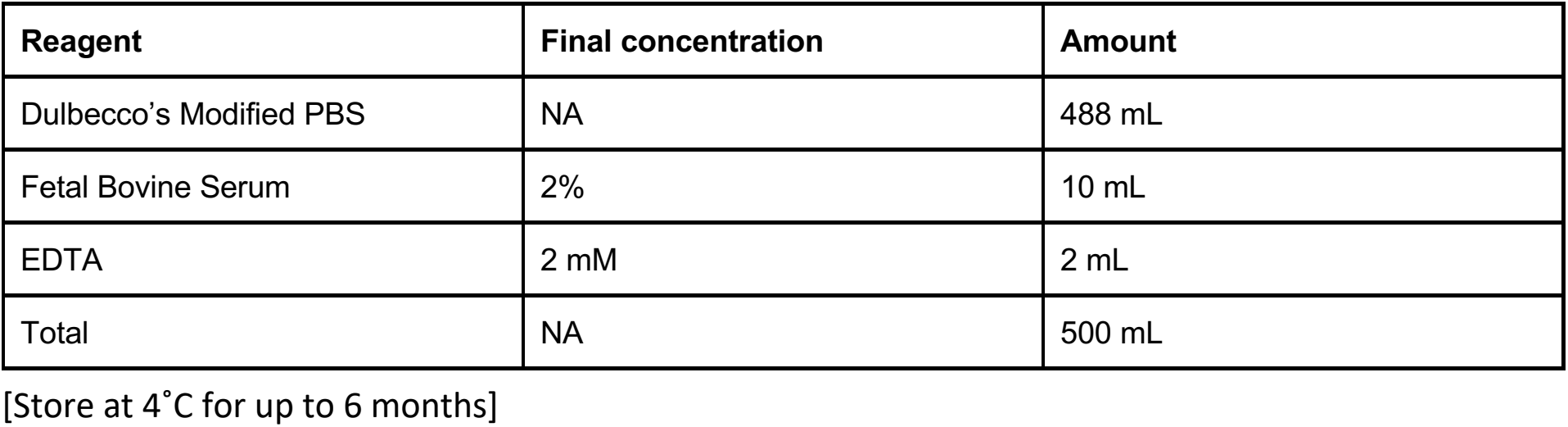

| **Reagent** | **Final concentration** | **Amount** |
|---|---|---|
| Dulbecco’s Modified PBS | NA | 488 mL |
| Fetal Bovine Serum | 2% | 10 mL |
| EDTA | 2 mM | 2 mL |
| Total | NA | 500 mL |

[Store at 4˚C for up to 6 months]

## CRISPR-Cas9 electroporation of primary tonsil cells

**Timing: [∼6 h]**

This step introduces Cas9:gRNA RNP complexes into cryopreserved tonsil mononuclear cells by electroporation, achieving gene knockout prior to tonsil cell activation.

1. Thaw cryopreserved tonsil cells in a 37°C water bath.
  a. Immediately transfer to 10 mL pre-warmed medium and pellet at 400 x g for 5 min at RT.
  b. Carefully aspirate and discard the supernatant.
  c. Resuspend in complete medium containing 100 μg/mL DNase I and 0.5 μg/mL BAFF.
  d. Incubate at 37°C, 5% CO₂ for 1 h to allow recovery from freeze-thaw stress.
  **NOTE:** To maximize cell viability, reduce centrifuge deceleration to 4/10 or less throughout. [see troubleshooting guide] **NOTE:** Adding DNase I during recovery prevents cell clumping caused by DNA released from damaged cells during the thaw. **NOTE:** RNP complexes can be assembled during the cell resting stage if you would like to minimize preparation time (see Step 15 of Preparation of gRNA and RNP complex formulation). **NOTE:** Bring P3 Primary Cell Nucleofection Solution to RT.
2. Count viable cells.
  a. Pellet at 400 x g for 5 min at RT.
  b. Carefully aspirate the supernatant.
  c. Wash 1-2 times in RT PBS to completely remove medium, which can contain RNases.
3. Resuspend cells in P3 Primary Cell Nucleofection Solution at:
  a. 16-well strips: 1-4 × 10^6^ cells per 20 µL.
  b. Cuvette: 1-2 × 10^7^ cells per 100 µL.
  **CRITICAL:** P3 solution is toxic to cells if incubation exceeds 15-20 min. Prepare RNPs in advance so electroporation follows immediately after resuspension of cells in P3. **NOTE:** Account for volume of cell pellet when bringing to final volume in P3.
4. Assemble each electroporation reaction in sterile eppendorf tubes:
  a. 16-well strips: add max. 4 µL of the prepared RNP complex to 20 μL cell suspension.
  b. Cuvette: add max. 20 μL of the prepared RNP complex to 100 µL cell suspension.
  c. Pipette gently 3-5 times to mix. Avoid bubbles.
5. Transfer the entire reaction to one well of a 16-well strip or cuvette (4D-Nucleofector X Kit S or <u>4D-Nucleofector X Kit L; Lonza</u>). Tap gently to remove air bubbles.
6. Insert the Nucleocuvette into the 4D-Nucleofector X Unit. Select the EH-100 pulse program and initiate electroporation. **NOTE:** The EH-100 program was optimized for unstimulated primary human lymphocytes and gives consistently successful editing of tonsil cells without excess cell death. Do not substitute other programs without re-optimization.
7. Immediately after electroporation, add pre-warmed (37°C) serum-free RPMI to the Nucleocuvette.
  a. Incubate for 15 min at 37°C, 5% CO_2_ to allow initial cell recovery.
    ■ 16-well strips: add 80 µL RPMI.
    ■ Cuvette: add 900 µL RPMI.
8. Transfer cells to a fresh tube, 96-well round-bottom tissue culture plate for 16-well strips, or 6-well plate for Nucleocuvettes.
  a. Rinse each vessel with complete medium containing 20% FBS and 1 µg/mL BAFF.
  b. Add this rinse volume to the same tube/well with electroporated cells.
    ■ 16-well strips: rinse with 100 μL.
    ■ Cuvette: rinse with 1 mL.
9. Incubate at 37°C with 5% CO₂ for >3 h before proceeding to organoid assembly.

## Assembly of tonsil immune organoids and LAIV stimulation

**Timing: Day 0: ∼2 h setup; Day 1: media supplementation; Days 2-6: media exchange**

Electroporated tonsil cells are embedded in VitroGel ORGANOID-1 hydrogel and cultured for 7 days.

10. Add 200 μL pre-warmed complete medium supplemented with 0.5 μg/mL recombinant human BAFF to each well of a 96-well V-bottom plate. Keep the plate at 37°C until organoid plating.
11. Count viable cells.
  a. Wash in complete medium and pellet at 400 x g for 5 min at RT.
  b. Carefully aspirate and discard the supernatant.
  **NOTE:** It is typical to lose 50% of cells in the electroporation step. [see troubleshooting guide] **NOTE:** To minimize handling time at high density, spin down and prepare one sample at a time (Steps 27-31). **NOTE:** For convenient ICE analysis, plate a well of non-targeting control (NTC)- and targeting-gRNA cells in standard 96-well plate format (without VitroGel) and perform DNA extraction (QuickExtract) at day 3-7. (See Assessment of CRISPR editing efficiency.)
12. Resuspend cells at final 5 x 10^8^ cells/mL in complete medium. **NOTE:** Account for the cell pellet volume. Actual final cell density should be at least 2.5 x 10^8^ cells/mL. Note the actual density used, aiming for 5 x 10^8^ cells/mL, and ensure that values are internally consistent, especially between paired samples. **NOTE:** Each organoid contains only ∼7.5 µL of cells. The total volume will be small given that the cells are at high density.
13. Bring Vitrogel to RT before use.
14. Mix cell suspension and VitroGel at 1:1 ratio (by volume). **NOTE:** Live Attenuated Influenza Vaccine (LAIV) is used to elicit antigen-specific B cell and T cell responses in the tonsil immune organoids, providing context for measuring CXCL13 expression in Tfh cells during genetic perturbations.
  a. For antigen stimulation, add LAIV (FLUMIST QUADRIVALENT) at a ratio of 0.05:1:1 (LAIV:cells:VitroGel). For unstimulated controls, add sterile PBS in place of LAIV.
  b. Mix thoroughly, being careful to avoid introducing air bubbles.
  c. Incubate 16 min at RT. **NOTE:** Do not alter the 1:1 ratio of cell suspension and VitroGel to account for cell densities < 5 x 10^8^ cells/ml. This ratio is strictly based on volume.
15. Pipette very slowly 15 μL of the cell-VitroGel mixture, allowing a droplet to form on the tip; dispense only to the first stop.
  a. Carefully place the droplet into the well by directly touching it to the surface of the medium (**Fig 1**). Upon touching the droplet to medium, it will drop into the well and slowly sink.
  b. For mixtures with antigen stimulation, increase drop volume to 15.5 µL.
  c. Droplets contain ∼3.8 x 10^6^ cells each.
  **CRITICAL:** If the drop formation is not working (solution not viscous enough), wait 5 more min before attempting to dispense organoids. Pipette slowly and avoid introducing air bubbles. [see troubleshooting guide]
16. Place the 96-well plate in a humidified incubator at 37°C with 5% CO₂. Handle plates carefully to minimize plate disruption.
17. Day 1: Carefully add 100 µL complete medium supplemented with 0.5 μg/mL BAFF.
18. Every 1-3 days after: Carefully remove 150 µL supernatant from each well without disturbing the organoid droplet and replace volume carefully using fresh complete medium supplemented with 0.5 μg/mL BAFF. Monitor culture media and adjust frequency of media exchange as needed, i.e. if media becomes yellow. **NOTE:** Aspirate from the edge of the well, away from the hydrogel droplet. Disturbing the droplet will fragment the organoid and reduce culture consistency. Distribute fresh medium slowly and carefully. Avoid using multi-channel pipettes throughout.

**Figure 1:**
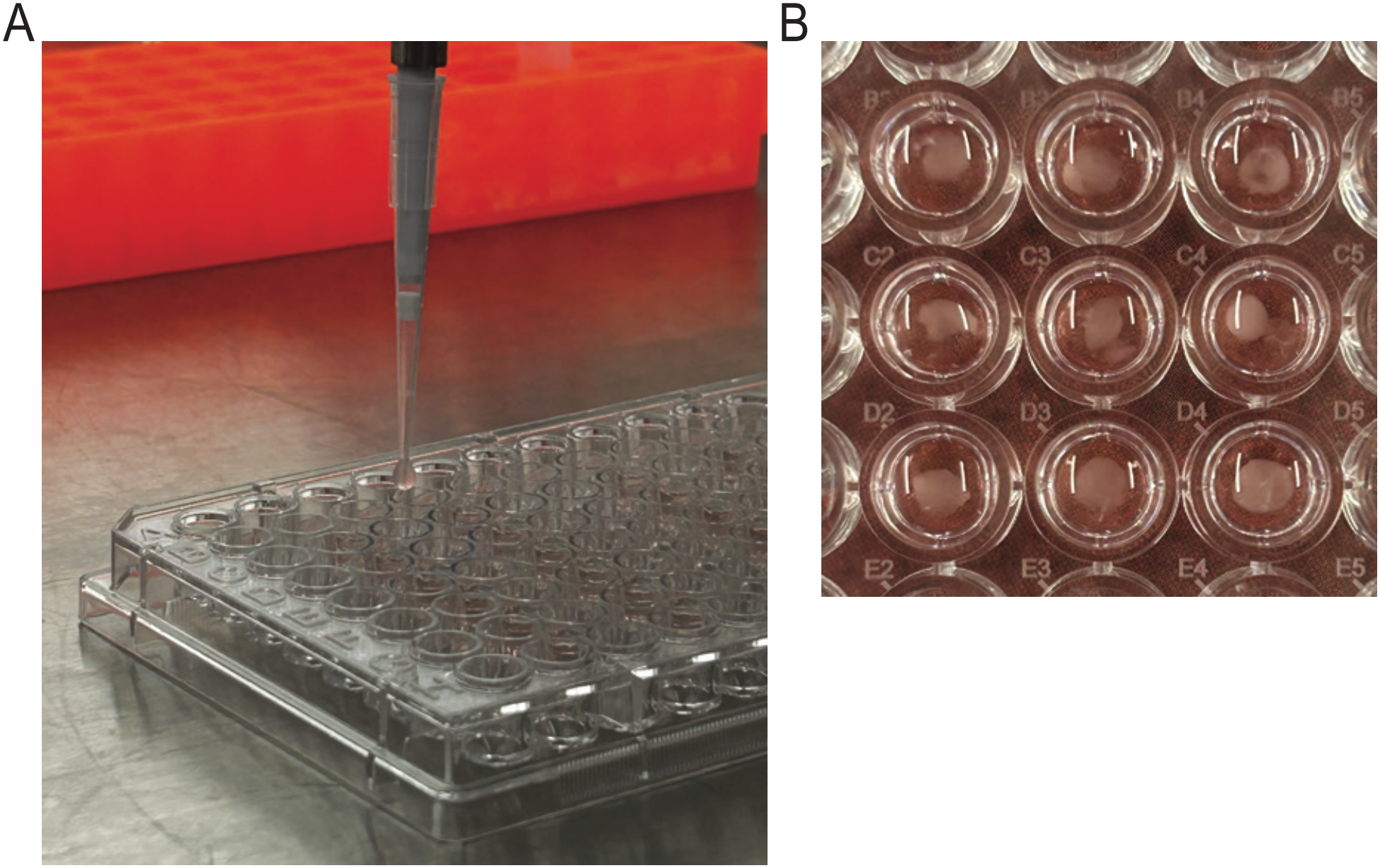
Demonstration of organoid droplet formation. A) A droplet should form at the end of the pipette tip, which is then placed into media. B) Properly formed organoids appear as pale blobs which sink to the bottom of the plate. Photographed here on a red background for improved contrast of pale blobs in pink media.

## Intracellular CXCL13 staining and flow cytometric analysis of GC-Tfh cells

**Timing: Day 7: ∼4 h cell harvest and staining**

This step identifies mature germinal center T follicular helper cells (GC-Tfh cells) using flow cytometry for the chemokine CXCL13.

19. On day 7: Harvest cells for flow cytometry staining.
  a. Pre-warm Cell Recovery Solution to 37°C. **NOTE:** It is important that the Cell Recovery Solution is maintained at or near 37°C throughout the recovery process. Minimize time at RT and do not centrifuge at 4°C.
  b. Carefully collect culture supernatant without disturbing the organoid. Save the collected supernatant from each well for ELISAs as needed (see CXCL13 ELISA quantification from culture supernatants). Snap freeze at -80°C until use.
  c. Add 200 µL/well VitroGel Cell Recovery Solution and incubate for 3 min at 37°C.
  d. Pipette mix to check if the organoid matrix is dissolved.
  e. Repeat as needed until fully dissolved. Once visibly dissolved, return to 37°C for additional 3 min and then proceed immediately to spin down at 450 x g for 5 min at RT.
  f. Discard the supernatant. **NOTE:** Centrifugation at RT is essential to prevent matrix re-polymerization.
  g. Cells are now in single cell suspension and ready for staining or other readouts.
20. Wash cells in 200 μL FACS buffer. **OPTIONAL:** Count viable cells.
21. Pellet at 600 x g for 3 min. Discard supernatant.
22. Stain cells using LIVE/DEAD Fixable Dye, Human TruStain FcX (5 μL/well), and the following surface panel: CD14 (1/400), CD16 (1/400), CD19 (1/400, dump gate for non-T cells); CD8 (1/400, to exclude cytotoxic T cells); CD4 (1/200); CD3 (1/100); CXCR5 (1/50); PD-1 (1/200); CD69 (1/400).
  a. Surface panel stain for 30 min at 4°C in the dark.
  **NOTE:** GC-Tfh cells are gated as: viable, CD14⁻ CD16⁻ CD19⁻ CD3^+^, CD8⁻ CD4^+^, CXCR5⁺ PD-1ʰⁱ. Wash cells with FACS buffer at 600 x g, 3 min. Discard supernatant.
23. Resuspend cells in 100 μL Cytofix/Cytoperm solution.
  a. Incubate for 20 min at 4°C in the dark.
  **CRITICAL:** From this point, cells are fixed and permeabilized. Work in the dedicated BD Perm/Wash buffer for all subsequent wash steps. Do not use FACS buffer until final resuspension, as it will re-seal cell membranes.
24. Wash cells twice in BD Perm/Wash buffer at 750 x g, 3 min.
25. Resuspend cells in 50 μL Perm/Wash buffer containing 2 μL Human TruStain FcX.
  a. Incubate 5 min 37°C in the dark.
26. Directly add 50 μL Perm/Wash buffer containing 5 μL anti-CXCL13 antibody.
  a. Incubate 30 min at 37°C in the dark.
27. Wash cells twice with Perm/Wash buffer.
  a. Resuspend in 200 μL FACS buffer for analysis.
28. Acquire on a flow cytometer.
  a. Aim to record a minimum of 50,000-100,000 live T cells. [see troubleshooting guide]

## CXCL13 ELISA quantification from culture supernatants

**Timing: ∼5h**

Secreted CXCL13 in day 7 organoid supernatants is quantified by ELISA as a functional, cell-free readout of the CXCL13⁺ GC-Tfh effector program. Supernatants should be collected before cell harvest and stored at -80°C until batch analysis.

29. Thaw supernatants at 4°C.
30. Dilute supernatants ∼1:10 in the provided assay diluent.
  a. Donors and conditions will vary but typically require dilution between 1:2 and 1:20.
31. Perform the BLC/CXCL13 Human ELISA according to the <u>manufacturer’s instructions</u>.
32. Read absorbance at 450 nm on a plate reader.
33. Interpolate concentrations from the standard curve.
  a. Multiply interpolated values by the dilution factor for final CXCL13 concentration. [see troubleshooting guide]

## Assessment of CRISPR editing efficiency

**Timing: ∼4h**

Editing efficiency at each target locus is determined by Sanger sequencing of the PCR-amplified target region followed by ICE (Inference of CRISPR Edits) analysis. This confirms genetic knockout and allows exclusion of poorly edited samples. Alternatively, CRISPR editing of your target can be confirmed at the protein level by flow cytometry or Western blot.

34. On day 3-7, harvest cells from each gRNA electroporation condition.
  a. Pellet at 600 x g for 3 min. Discard supernatant.
  **NOTE:** It is convenient to plate cells in standard 96-well plate format, without hydrogel embedding, for this purpose (see Step 26). **CRITICAL:** Include non-targeting control for each donor. This is required for ICE analysis.
35. Extract genomic DNA using QuickExtract DNA Extraction Solution according to the <u>manufacturer’s instructions</u>.
  a. You need at least 1 x 10^5^ healthy cells for genomic DNA extraction.
  b. Resuspend in 50-100 μL QuickExtract.
  c. Transfer to PCR tube, run thermocycler: 68°C for 15 min, 95°C for 10 min, 4°C HOLD.
  d. Immediately proceed to PCR amplification, or store at -20°C for 1 week or at -80°C long-term. Do not maintain at 4°C for more than 2 h.
36. Perform PCR amplification of the target genomic locus using primers flanking the gRNA cut site (see Table S2 of Bracey et al., 2026 for primer sequences).
  a. Use Platinum II Hot-Start PCR Master Mix or similar on a thermocycler according to <u>manufacturer’s instructions</u>.
  b. Initial Denaturation: 94°C, 2 min.
  c. PCR cycles (x30): Denature at 94°C for 15 sec. Anneal at 60°C (universal annealing temperature for Platinum II Taq DNA Polymerase) for 15 sec. Extend at 68°C for 15 sec per kilobase of amplicon. (Typical amplicons are < 0.8 kb but verify and adjust according to your specific gRNA).
  d. Hold: 4°C.
37. Confirm successful PCR amplification by agarose gel electrophoresis.
38. PCR purify and submit amplicons for Sanger sequencing using suitable sequencing primers (see Table S2 of Bracey et al., 2026 for primer sequences).
39. Analyze Sanger sequencing traces using the Synthego ICE Analysis tool (https://ice.synthego.com) or a tool of your choice to calculate the knockout efficiency. **NOTE:** Because low editing efficiency may mask phenotypic effects, it is important to verify gene editing prior to interpreting experimental findings. Each donor and gRNA combination should be checked independently. [see troubleshooting guide]

## Expected outcomes

Following successful electroporation and organoid culture, editing efficiency and cell recovery will vary depending on the donor, targeted gene, and gRNA design. Using the EH-100 program with the P3 Nucleofector kit, ICE scores typically range from 70% to 100% in primary tonsil cells (Fig. 2), while non-targeting control (NTC) cells show no detectable indels. Following single-cell dissociation at day 7, NTC organoids typically yield approximately ∼0.5-1 x 106 viable cells per organoid, with 55%-75% viability. Cell viability and recovery may differ depending on the targeted gene.

**Figure 2:**
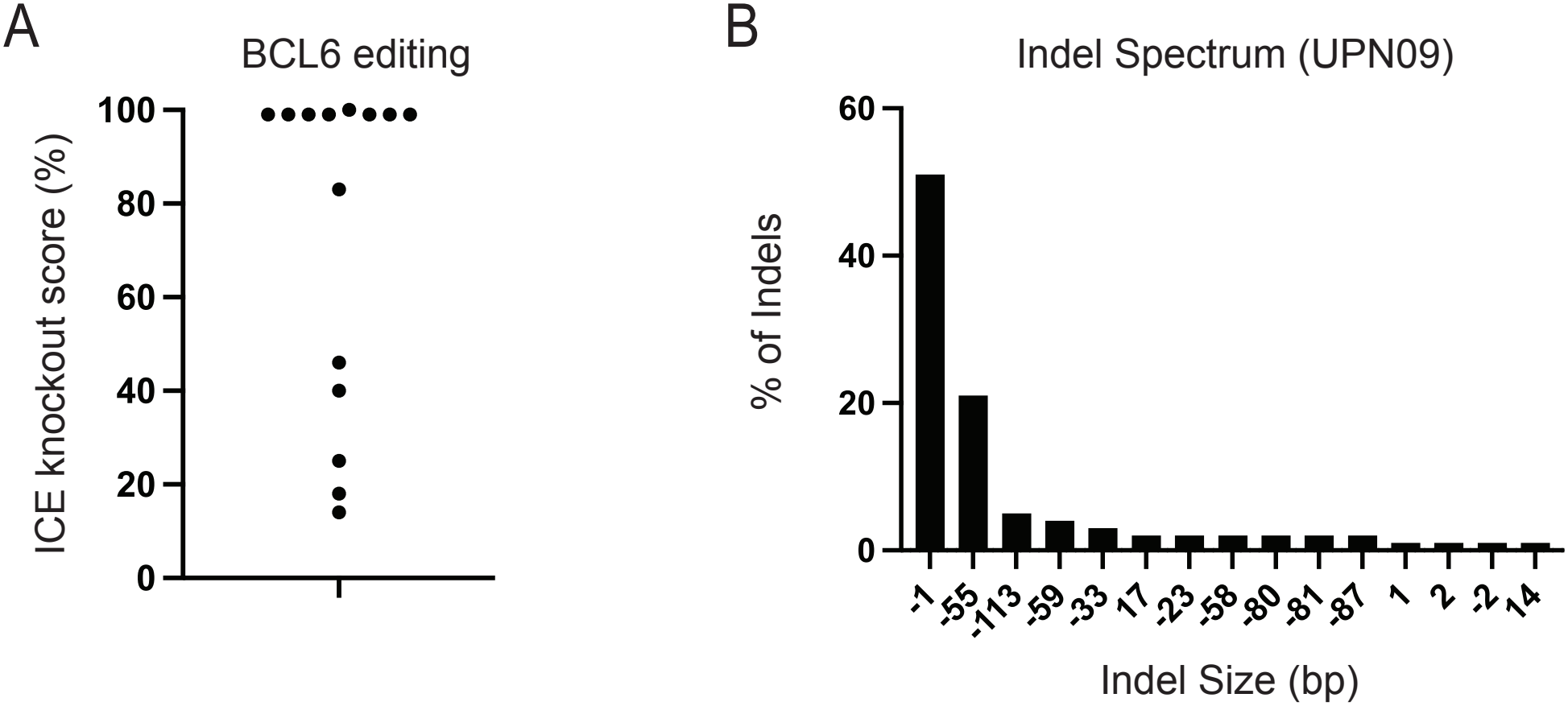
ICE analysis of BCL6 editing. A) BCL6 editing efficiency across 14 donors following electroporation with BCL6-targeting gRNAs (EH-100, P3 kit). Median = 99%. B) Representative indel size distribution for a single high-efficiency donor (UPN09; KO score 100%). Data from Bracey et al. (Table S3).

NTC organoids from young donors (≤30 years) typically secrete 0.5-10 ng/mL CXCL13 in day 7 supernatants with daily medium exchanges. Differences in cell viability and recovery between experimental conditions may contribute to variation in CXCL13 concentrations. CXCL13 secretion should be interpreted with viable cell counts and intracellular CXCL13 expression. Normalization to viable cell numbers may be appropriate when comparing conditions with substantial differences in cell recovery, although this does not account for changes in the relative abundance of CXCL13-producing cells. For intracellular CXCL13 analysis, germinal center Tfh (GC-Tfh) cells are identified by gating on viable cells, CD19⁻CD16⁻CD14⁻CD3⁺ cells, CD8⁻CD4⁺ cells, and CXCR5⁺PD-1ʰⁱ cells (Fig. 3). CXCL13 expression is typically highest in activated CD69⁺ GC-Tfh cells (Fig. 4).

**Figure 3:**
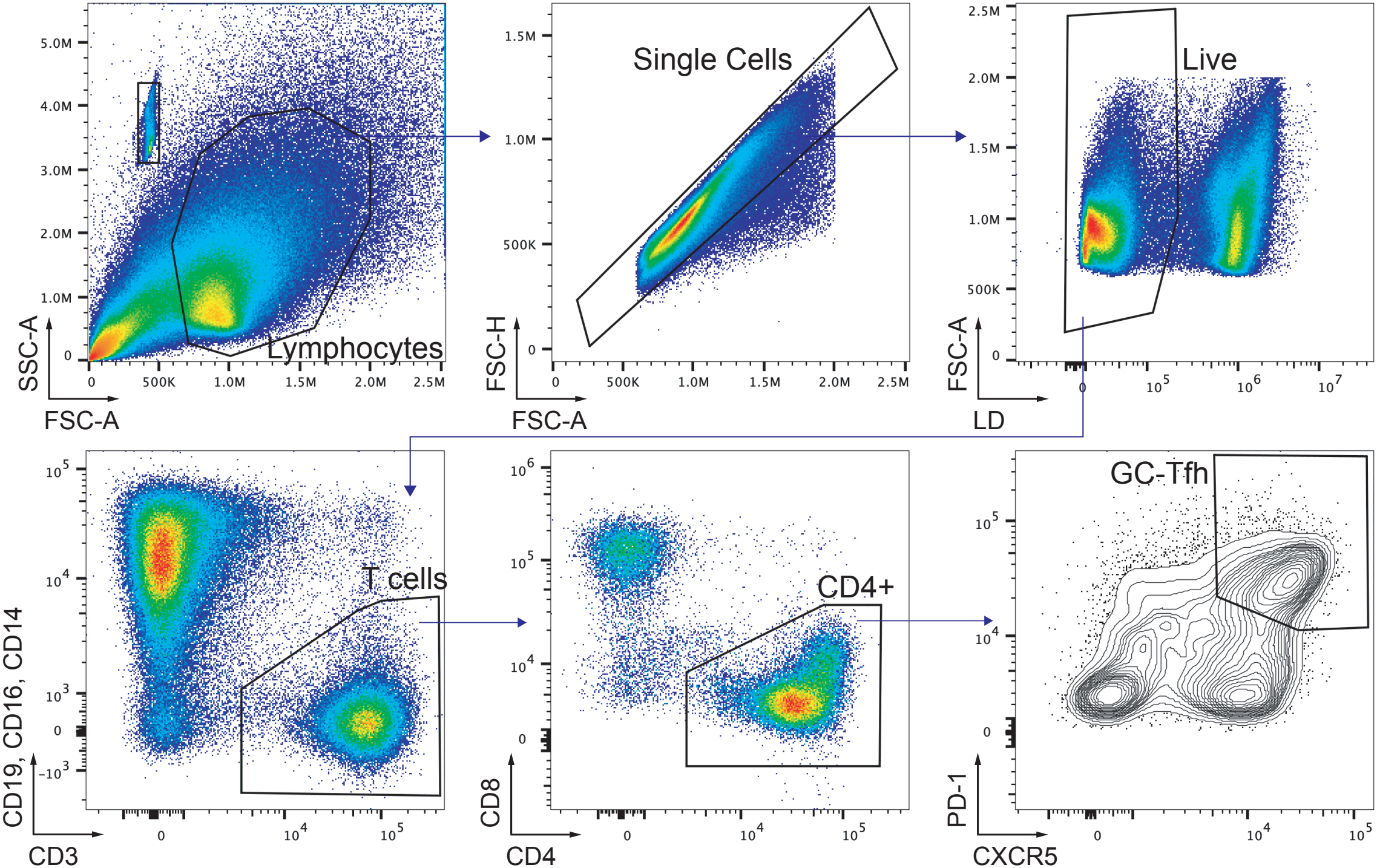
GC-Tfh cell gating strategy. Single cell suspensions were analyzed following electroporation and 7 days of organoid culture. Sequential gating was applied as follows: (1) scatter gating to exclude a) debris and b) doublets; (2) LIVE/DEAD Fixable Dye to exclude dead cells; (3) dump gate (CD14⁻ CD16⁻ CD19⁻) to exclude non-T cells; CD3^+^ to select T cells, (4) CD8^-^ CD4^+^ to select CD4⁺ T cells; (5) CXCR5 vs. PD-1 to define GC-Tfh cells (CXCR5⁺ PD-1ʰⁱ). ICOS is an additional marker that can be used.

**Figure 4:**
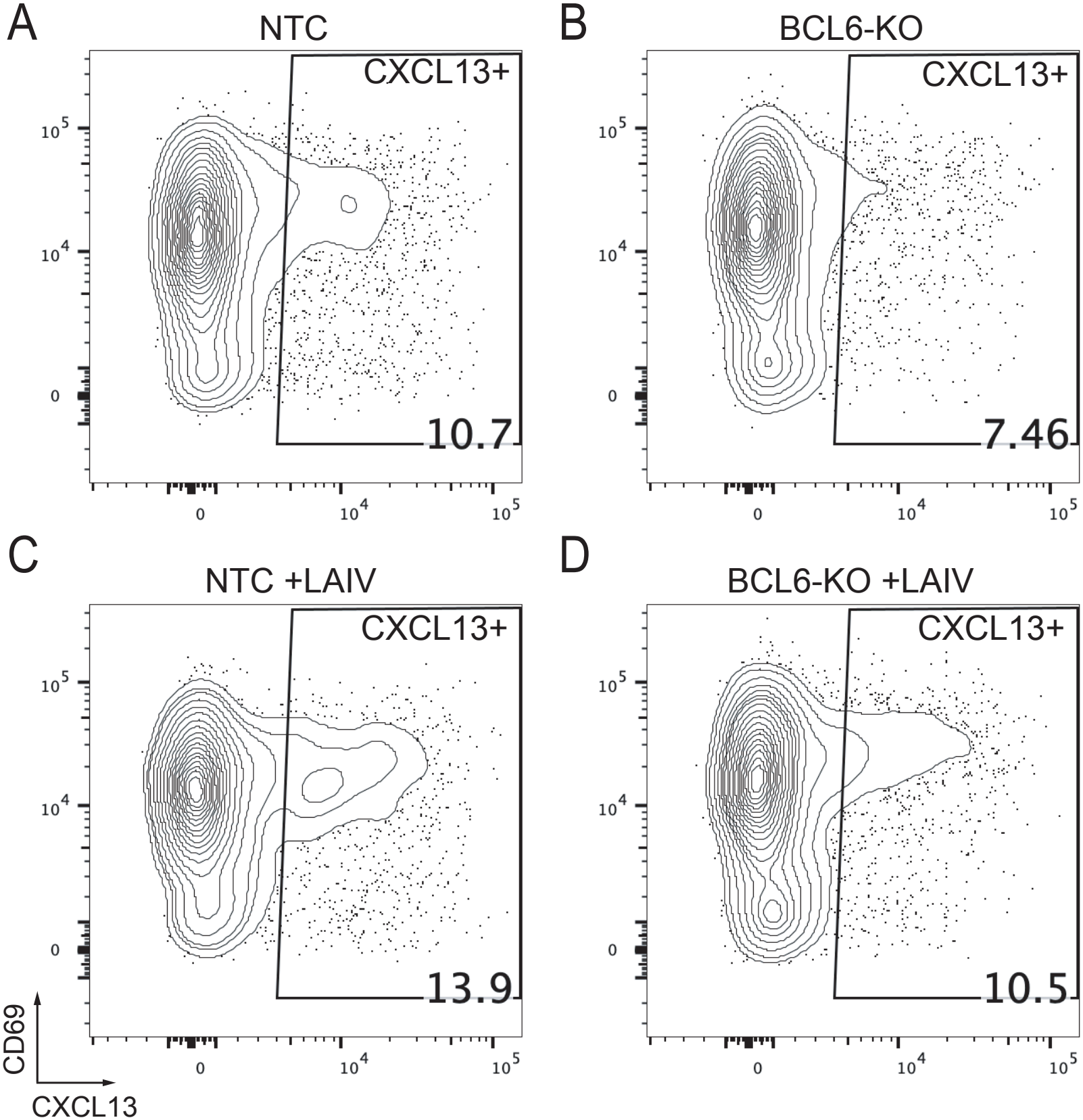
CXCL13 intracellular staining. Single cell suspensions were analyzed following electroporation with NTC or BCL6-targeting gRNA and 7 days of organoid culture. All plots are pre-gated on GC-Tfh cells. A) NTC, B) BCL6-KO, C) NTC with LAIV stimulation, D) BCL6-KO with LAIV stimulation.

Genetic perturbations can be evaluated in both unstimulated and Live Attenuated Influenza Vaccine (LAIV)-stimulated organoids. LAIV provides a relevant antigen for activation, allowing the effects of gene editing on Tfh cells to be examined in the context of vaccine stimulation.

## Limitations

This protocol uses tonsil tissue, which is an accessible source of GC B cells and T cells, but may not fully capture the biology of lymph node or splenic GCs. The organoid system preserves key features of GC responses^2^ but cannot replicate systemic antigen trafficking, long-term affinity maturation, or recall immune responses that depend on circulating memory cells.

Whole-tonsil CRISPR knockout perturbs all cell types expressing the target gene, not only T cells. Magnetic and flow-based enrichments can be incorporated into this protocol to enable cell type-specific electroporation. Note that both the enrichment and the electroporation steps will decrease output cell counts; increase input cell numbers accordingly.

CRISPR editing efficiency varies by donor, gRNA, and batch of Cas9 protein. Phenotypes may be reduced in samples with knockout scores <70% or in samples where the knockout score cannot be determined (and/or undetectable change in protein expression). Thus, it is important to verify knockout efficiency before interpreting negative results. Combinatorial knockout of multiple transcription factors is technically feasible but may reduce cell viability and/or editing efficiency.

Baseline donor characteristics can vary substantially and can shape functional outputs. For example, increased donor age is associated with reduced mature GC-Tfh cell frequency and CXCL13 expression. Be cognizant of donor characteristics that may affect functional outputs when designing experiments.

## Troubleshooting

### Problem 1

Low cell viability after thawing (less than 50%; related to Step 1).

### Potential solution

Cells may exhibit reduced viability if thawed too slowly or left in DMSO-containing freezing medium for an extended period.

- Thaw cryopreserved cells rapidly in a 37°C water bath.
- Immediately transfer cells to 10 mL of pre-warmed complete medium to dilute the DMSO.
- Pellet cells within 5 min of thawing to remove residual DMSO.

### Problem 2

High cell death following electroporation (greater than 50%; related to Step 11).

### Potential solution

Excessive cell death may result from prolonged exposure to P3 Nucleofection Solution, use of an inappropriate electroporation program, or insufficient recovery following electroporation.

- Minimize the time cells remain in P3 Nucleofection Solution to less than 15 min before electroporation.
- Confirm that the EH-100 pulse program is selected.
- Immediately following electroporation, add pre-warmed serum-free medium and allow cells to recover before transferring to complete medium supplemented with BAFF.

### Problem 3

Organoid droplets disintegrate or fail to polymerize (related to Step 15).

### Potential solution

Improper cell suspension-to-VitroGel ratios, temperature, or handling may interfere with droplet formation and hydrogel polymerization.

- Mix the cell suspension and VitroGel at a 1:1 volume ratio at room temperature (20–25°C).
- Allow the mixture to increase in viscosity before dispensing. If droplets do not maintain their shape, incubate the mixture for an additional 5 min before plating.
- Dispense droplets slowly and avoid introducing air bubbles.
- Ensure that the culture medium and 96-well plate are pre-warmed to 37°C before dispensing organoids.

### Problem 4

Low or absent intracellular CXCL13 staining (related to Step 28).

### Potential solution

Low CXCL13 staining may result from poor cell viability, donor-dependent differences in CXCL13 expression, or incomplete intracellular staining.

- Confirm adequate cell viability before stimulation. Samples with less than 50% viability may yield unreliable results.
- Consider donor age when interpreting CXCL13 expression. GC-Tfh cells from older donors may exhibit substantially reduced CXCL13 expression compared with those from younger donors.
- Perform intracellular CXCL13 antibody staining at 37°C for the specified incubation period to ensure adequate detection.
- Include an appropriate positive control sample to distinguish low biological expression from technical staining failure.

### Problem 5

GC-Tfh gate is empty or contains very few cells (related to Step 28).

### Potential solution

Low GC-Tfh cell recovery may result from poor sample viability, donor-dependent differences in GC-Tfh frequency, or incomplete dissociation of the VitroGel matrix.

- Confirm that cell viability is greater than 50%. Adjust the feeding schedule or initial cell density if viability is consistently low.
- Consider donor age when interpreting GC-Tfh frequencies, as these populations may be reduced in older donors.
- Analyze freshly isolated tonsil cells from the same donor as a reference to confirm the flow cytometry gating strategy.
- Maintain VitroGel Cell Recovery Solution at 37°C throughout organoid dissociation. Avoid cooling samples during this process.
- If the hydrogel does not dissolve completely, repeat the 37°C incubation for 3 min, up to five times, with additional gentle pipetting to facilitate matrix disruption.

### Problem 6

CXCL13 ELISA signal is below the detection limit in non-targeting control (NTC) organoids (related to Step 33).

### Potential solution

Low CXCL13 concentrations may result from excessive sample dilution or donor-dependent differences in CXCL13 secretion.

- Reduce the dilution factor of organoid supernatants and repeat the ELISA.
- Include supernatants from a young donor (less than 30 years) as an internal reference, when available, to confirm detectable CXCL13 secretion under the experimental conditions.

### Problem 7

Low CRISPR-Cas9 editing efficiency (ICE knockout score less than 50%; related to Step 39).

### Potential solution

Low editing efficiency may result from suboptimal Cas9-ribonucleoprotein assembly, reduced Cas9 activity, ineffective gRNA design, or poor cell recovery following thawing.

- Confirm Cas9 activity using a previously validated positive control gRNA, such as one targeting BCL6.
- Verify the gRNA-to-Cas9 ratio during RNP assembly and optimize the RNP amount if necessary.
- Use fresh Cas9 aliquots and avoid repeated freeze-thaw cycles.
- Design and test alternative gRNAs if editing efficiency remains low.
- Verify PCR amplification and sequencing quality, and redesign PCR primers if necessary to ensure accurate ICE analysis.

## Resource availability

- **Lead contact:** Further information and requests for resources and reagents should be directed to and will be fulfilled by the lead contact, Mark M. Davis
- **Technical contact:** Technical questions on executing this protocol should be directed to and will be answered by the technical contact, Casey Beppler
- **Materials availability:** This study did not generate new unique reagents. All reagents are commercially available as listed in the Key Resources Table.
- **Data and code availability:** Single-cell RNA-seq data associated with the primary research manuscript have been deposited at GEO: GSE270554 and are publicly available. This protocol does not generate new datasets. No custom code was generated.

## Acknowledgments

We thank Lei Chen, Jie Zhang, and Deeksha Lahori for processing tonsil and peripheral blood samples and all members of the Davis lab for critical input and discussion. We thank the German Research Foundation (DFG) for funding the Walter Benjamin Program [T.B.]. This research was supported by grants from the Open Philanthropy Foundation [M.M.D.], the National Institutes of Health (NIH 3U19AI057229-17S1 [M.M.D.], NIH P01 AI153559-01 [M.M.D.], and 1F32AI186256-01 [C.B.]), and the Howard Hughes Medical Institute [M.M.D.].

## Author contributions

N.A.B. developed the hydrogel-supported tonsil immune organoid format; C.B. and T.B. developed and optimized the CRISPR-Cas9 electroporation protocol. C.B. optimized intracellular CXCL13 staining. E.S. optimized and performed tonsil processing. A.H.L. contributed to data acquisition and interpretation. N.A.B., C.B., and T.B. wrote the protocol. M.M.D. supervised, contributed to conceptualization, and acquired funding.All authors reviewed and approved the final manuscript.

